# Lipofected mRNAs are spliced in human cells

**DOI:** 10.64898/2026.12.09.772708

**Authors:** Cameron W. Berry, Danielson Baia Amaral, Alejandro Diaz de la Vega Gonzalez, Mary Cathleen McKinney, Maria Eugenia Cortina, Victor Daniel Aldas Bulos, Ariel Alejandro Bazzini

## Abstract

Transfection of *in vitro* transcribed messenger RNA (mRNA) is widely used to deliver a defined mRNA isoform to cells, both in experimental settings and in mRNA-based therapeutics. This approach is commonly taken to bypass further processing by the cellular splicing machinery, even though post-transcriptional splicing has been reported. Here we show that lipofected mRNAs are spliced in human cells at canonical splice donor and acceptor sites, and that this splicing is suppressed by mutation of the donor site and by inhibition of the core spliceosome component SF3B1. Spliceosomal processing of exogenously delivered transcripts can have important implications for the design and interpretation of experiments that rely on transfected mRNAs, and for the design of mRNA therapeutics.

## Introduction

Delivery of defined and correct mRNA isoforms into cells is a fundamental approach in biological research and therapeutic strategies (Sahin et al., 2014). While transient transfection or viral transduction of DNA constructs can allow for the transcription of encoded mRNAs, the nascent mRNAs produced from DNA templates are subject to co-transcriptional mRNA processing events, including splicing and 3’ cleavage, which can lead to production of unintended mRNA isoforms (Baranick et al., 2008). Directly transfecting *in vitro* transcribed (IVT) mRNAs, therefore, has emerged as a generally adopted approach for supplying cells with a specific mRNA isoform based on the assumption that these transfected mRNAs are no longer processed in the cell (Loughran et al., 2025). This assumption rests on the view that splicing occurs largely co-transcriptionally and that the majority of transfected mRNAs remain in the cytoplasm, segregated from the nuclear spliceosome. While previous studies have indicated that post-transcriptional splicing of IVT mRNAs occurs (Munoz et al., 2009; Robson-Dixon & Garcia-Blanco, 2004), the sequence requirements, spliceosome dependence, efficiency and consequences for protein output of this processing have not been systematically examined.

Bicistronic reporters (also referred to as dual gene expression reporters) contain two independently translated coding regions (Figure 1A). These are commonly used to detect internal ribosome entry site (IRES) activity, which are prominent in many virus genomes (Jang et al., 1988; Mailliot & Martin, 2018; Sherlock et al., 2026) and they have also been identified in eukaryotic genes (Bert et al., 2006; Hellen & Sarnow, 2001; Koch et al., 2025). Bicistronic reporters are particularly susceptible to false positive results if splicing occurs in-frame, such that the second coding region is translated by ribosomes that initiated in the first coding region or if the sequence inserted between the two reporter genes drives transcription of the downstream reporter gene (Akirtava et al., 2022; Baranick et al., 2008; Kozak, 2005; Van Eden et al., 2004). Current recommendations for the design and interpretation of experiments involving the use of eukaryotic dual gene expression reporters (Loughran et al., 2025) suggest that bicistronic reporters should be *in vitro* transcribed and the mRNAs transfected into cells to allow for the controlled delivery of a specific mRNA isoform, bypassing potential splicing events.

**Figure 1.**
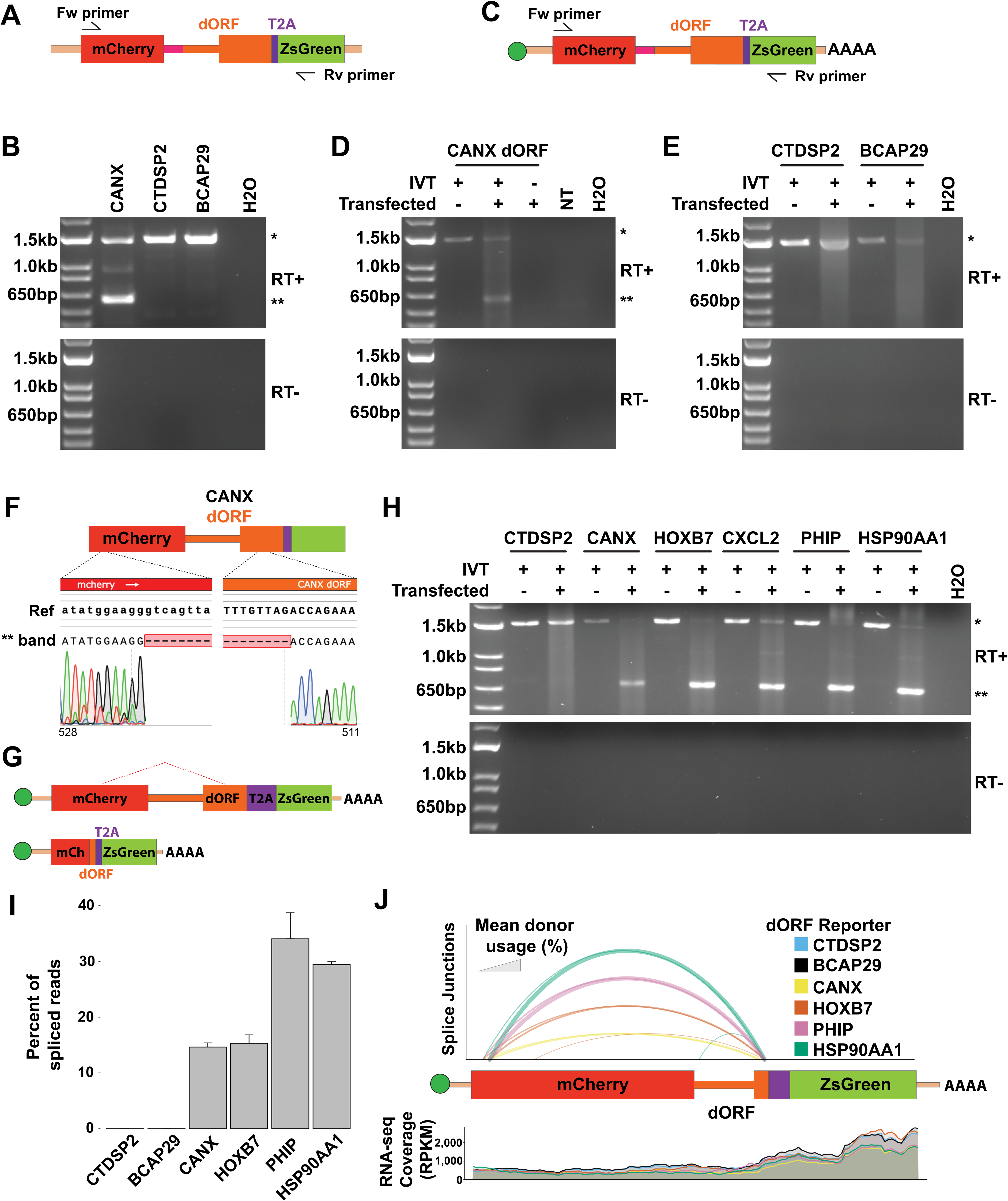
Transfected bicistronic mRNAs are spliced in HEK293T cells. Diagrams of Lentivirally transduced (**A**) or mRNA transfected (**C**) bicistronic reporters with primer locations indicated for RT-PCR. (**B**) Agarose gel with RT-PCR products for CANX, CTDSP2 and BCAP29 3’UTR bicistronic reporters lentivirally transduced in HEK293T cells. RT-PCR results for CANX (**D**) or CTDSP2 and BCAP29 (**E**) bicistronic reporter transfected as mRNA using Lipofectamine Messenger Max into HEK293T cells. A (-) for IVT indicates the IVT reaction lacked RNA polymerase and (-) for transfected indicates cDNA created from IVT mRNA (**D**). (**F**) Sanger sequencing data from ** band isolated from (**D**) indicating splicing event from mCherry into CANX dORF. (**G**) mRNA model of spliced CANX reporter sequenced in (**F**). (**H**) Agarose gel with RT-PCR of bicistronic CTDSP2, CANX, HOXB7, CXCL2, PHIP, and HSP90AA1 reporters transfected as mRNA. (**I**) Quantification of spliced reads spanning the splice donor relative to reads in the unspliced reporter from RNA-seq data generated from cells transfected with the indicated bicistronic mRNA reporter. (**J**) Sashimi plots and read coverage generated from RNA-seq data from mRNA transfected cells indicating the presence of splice junctions across the CANX, HOXB7, PHIP and HSP90AA1 bicistronic reporters but not CTDSP2 or BCAP29 reporters. NT: no transfection; H2O: no template PCR control; RT+: reverse transcription reactions contained reverse transcriptase; RT-: no reverse transcriptase. * indicates expected RT-PCR product, ** indicates smaller PCR product.

Here, we show that IVT mRNAs transfected into HEK293T and HeLa cells using lipofection reagents are spliced, as confirmed by RNA-seq and Sanger sequencing of RT-PCR products. Splicing occurs at canonical donor and acceptor sites: mutations in the splice donor site altered the splice pattern of the transfected reporters, and the appearance of spliced isoforms is reduced when cells are treated with pladienolide B, an inhibitor of the core spliceosome component SF3B1. Because in-frame splicing of a bicistronic reporter produces a false-positive signal from the downstream coding region, these findings have direct consequences for the design and interpretation of reporter assays and raise the question of whether mRNAs delivered for therapeutic purposes are similarly processed.

## Results

To investigate IRES activity in 3’UTR elements that leads to translation of recently discovered downstream open reading frames (dORFs) (Bazzini et al., 2014; Deutsch et al., 2026; Mudge et al., 2022; Nobuta et al., 2020; Wu et al., 2020), we utilized a lentiviral bicistronic reporter construct containing a codon-deoptimized mCherry in the main coding region and ZsGreen lacking a start codon in the second coding region. Cloning of 3’UTR regions upstream and in-frame with a T2A ribosome skipping sequence and ZsGreen allowed the detection of dORF translation using fluorescence (Figure 1A). RT-PCR was performed on samples from cells expressing lentivirally-integrated bicistronic reporters with primers predicted to produce a single fragment of 1,464bp (Figure 1A). For BCAP29 and CTDSP2 dORF reporters, a single band was observed as expected but for the CANX dORF reporter smaller bands including a predominant band of ∼600bp appeared (Figure 1B). Sanger sequencing revealed it was a product of splicing (Extended Figure 1A).

Following current recommendations to test the activity of these reporters independent of splicing (Loughran et al., 2025), we performed mRNA transfections. We first *in vitro* transcribed (IVT) the bicistronic dORF reporters, including a poly(A) tail to promote mRNA stability, and transfected these 5’-capped mRNAs into HEK293T cells using Lipofectamine MessengerMax (Figure 1C). Strikingly, when we performed RT-PCR of the CANX bicistronic reporter at 24 hours post transfection (hpt) of IVT RNA in HEK293T cells, we observed a smaller band in addition to the expected full-length product (Figure 1D). This was not observed for the BCAP29 or CTDSP2 reporters (Figure 1E). This did not occur through DNA contamination in the IVT reaction, as the smaller band was not detected in cDNA generated from IVT CANX mRNA prior to transfection and controls lacking the IVT polymerase did not produce appreciable expression of the reporter (Figure 1D). Furthermore, it does not arise by template contamination, as untransfected (NT), no-template (H2O) and RT- controls produced no bands (Figure 1D). Sanger sequencing of this smaller band revealed the use of the same splice site as produced from the lentiviral reporter: a canonical splicing signature, a deletion flanked 5’ by a GT splice donor and 3’ by an AG splice acceptor. This indicates that these IVT mRNAs are indeed spliced following transfection (Figure 1F). This splicing event results in in-frame translation of the CANX dORF, T2A and the ZsGreen coding sequence from ribosomes initiating in mCherry (Figure 1G). SpliceAI (Jaganathan et al., 2019) analysis of the 3’UTRs revealed a high splice acceptor score in CANX, but not CTDSP2 or BCAP29 sequence (Extended Figure 1B).

To test whether other sequences with strong splicing signals can also be spliced following mRNA transfection, we expanded our analysis beyond the CANX dORF sequence. Transfection of IVT mRNA of a bicistronic reporter containing a constitutively spliced human TUBB intron also revealed a short isoform (∼600bp) of the reporter in addition to the full-length isoform (1574bp), in contrast to RT-PCR of the IVT mRNA pre-transfection or RT- controls (Extended Figure 1C). Additionally, we tested 4 other sequences with high SpliceAI (Jaganathan et al., 2019) acceptor scores (Extended Figure 1B) from the 3’UTRs of *HOXB7*, *CXCL2*, *PHIP*, and *HSP90AA1* and found that smaller bands were also detected in transfected samples, but not the IVT mRNA (Figure 1H). Sanger sequencing of these smaller bands (including from the human TUBB intron) revealed the presence of canonical splice donors and acceptors (Extended Figure 1D-H).

To visualize and quantify the splicing event with an orthogonal approach, we performed RNA-seq on mRNA transfected cells. Analysis of RNA-Seq data of transfected cells confirmed splicing of transfected bicistronic reporters (Figure 1I and J), with splicing rates at 24hpt ranging from 14.6% to 34.0% in bicistronic reporters containing CANX, HOXB7, PHIP or HSP90AA1 3’UTR sequences, but not for CTDSP2 or BCAP29 reporters consistent with the RT-PCR results (Figure 1D,E and H).

Importantly, the same splicing patterns were detected in HeLa cells: bicistronic mRNA reporters yielded spliced products for the *CANX*, *HOXB7*, *CXCL2*, *PHIP*, and *HSP90AA1* dORF sequences, but not *CTDSP2* (Extended Figure 1I). Thus, the splicing of lipofected IVT mRNAs is not restricted to HEK293T cells or to a single sequence.

To test whether the splice donor site was required for splicing of the transfected mRNA, we mutated the first position of the mCherry splice donor “GT” to “CT” (Figure 2A; Extended Figure 2A), which altered splicing of all transfected dORF reporter mRNAs (Figure 2B). This resulted in a reduction of the original ∼600bp spliced fragment, and the production of a new larger spliced isoform of ∼700bp, indicating splicing from an alternative downstream splice donor (Figure 2B). Sanger sequencing of the newly appeared bands (marked by ***) revealed a new splice donor with canonical 5’ GT splice donor (Extended Figure 2B and C).

**Figure 2.**
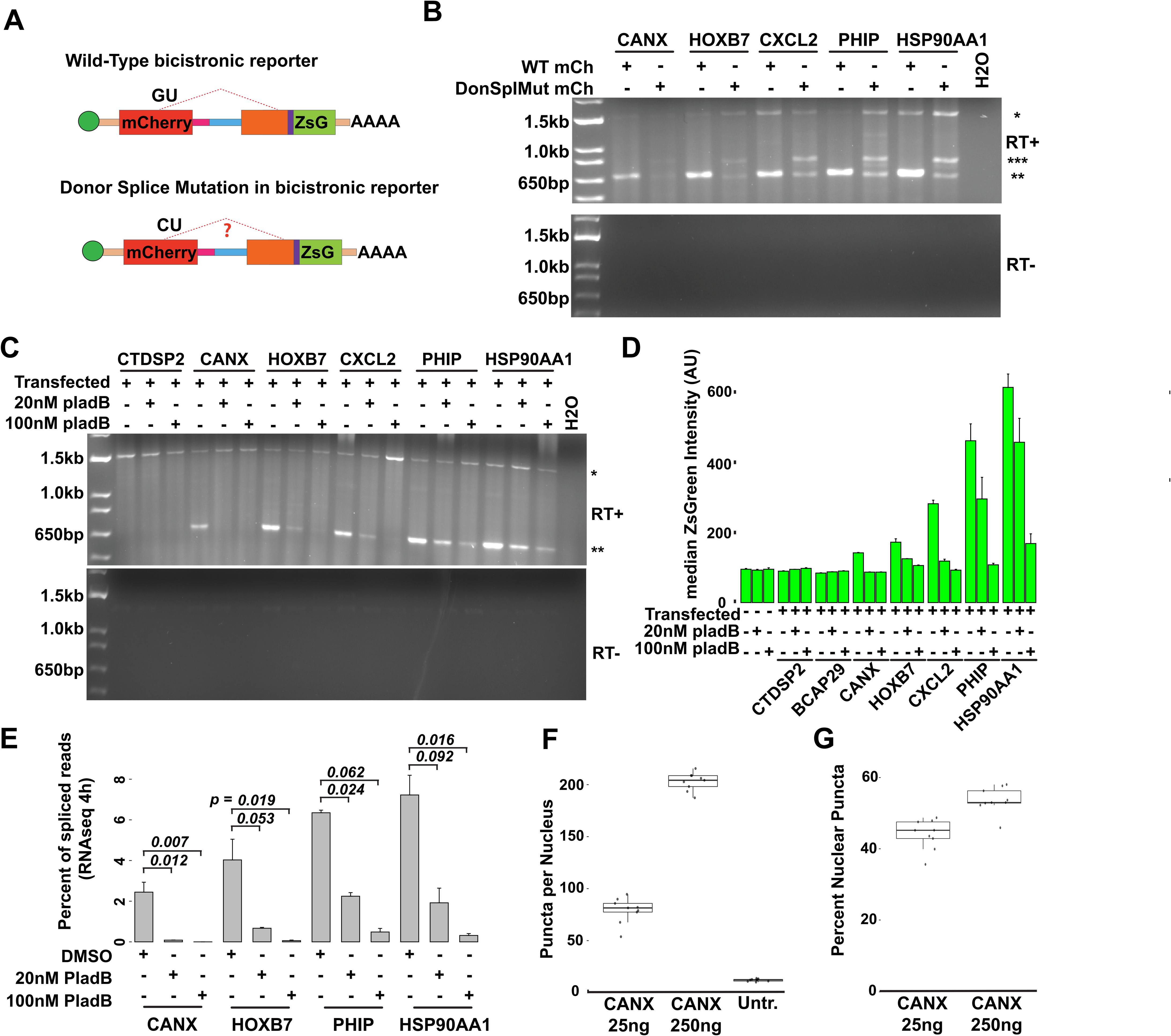
Splicing of transfected mRNA depends on canonical splice donor sequence and the function of core splicing component SF3B1. (**A**) Diagram of engineered 1nt mutation in the canonical splice donor from GU to CU in the bicistronic reporters. (**B**) Agarose gel of RT-PCR products of transfected CANX, HOXB7, CXCL2, PHIP and HSP90AA1 reporters transfected as mRNA with the wild-type donor sequence (“WT”) or with the 1nt mutation in the canonical splice donor (“DonSplMut”) in HEK293T cells. (**C**) Agarose gel of RT-PCR products of bicistronic CANX, HOXB7, CXCL2, PHIP and HSP90AA1 reporters transfected as mRNA to HEK293T cells also treated with DMSO, 20nM pladB or 100nM pladB 4 hours post transfection. (**D**) Barplot of quantification of ZsGreen fluorescence from HEK293T cells treated with DMSO, 20nM pladB or 100nM pladB 4 hours post mRNA transfection of bicistronic CANX, HOXB7, CXCL2, PHIP and HSP90AA1 reporters. (**E**) Quantification of spliced reads spanning the splice donor relative to reads in the unspliced reporter from RNA-seq data generated from cells transfected with the indicated bicistronic mRNA reporter with DMSO, 20nM pladB or 100nM pladB. Boxplot of the number of HCR puncta per nucleus (**F**) or percent of HCR nuclear puncta (**G**) in HEK293T cells transfected with 25ng or 250ng of the CANX IVT mRNA 4 hours post transfection. RT+: reverse transcription reactions contained reverse transcriptase; RT-: no reverse transcriptase. * indicates expected RT-PCR product, ** indicates previously identified splice product, *** indicates new RT-PCR band found in the donor splice mutant.

To determine whether the splicing of transfected mRNAs required the core splicing machinery, we supplemented cell media with 20nM or 100nM pladienolide B (pladB), an inhibitor of the core spliceosome component SF3B1 (Kim Guisbert et al., 2020; Kotake et al., 2007), prior to transfecting bicistronic reporter mRNA. This resulted in loss or reduction of the shorter spliced isoform for all bicistronic constructs tested in a concentration dependent manner (Figure 2C). Furthermore, we find that the ZsGreen intensity in cells transfected with all spliced dORF reporters decreases, while the mCherry signal increases, following pladB treatment (Figure 2D, Extended Figure 2D), which may suggest at least partial false-positive ZsGreen signal due to in-frame splicing.

RNA-seq data at 4 hours post transfection (hpt) confirmed that the addition of pladB reduced splicing by 67-fold, 13-fold and 23-fold for HOXB7, PHIP, HSP90AA1 reporters, respectively and completely for CANX reporter (Figure 2E). In addition, using HCR in situ hybridization we detected a large fraction of transfected mRNA reporters in the nucleus (Figure 2F, G, Extended Figure 2E-G) consistent with the observation of splicing. Together, these data demonstrate that a substantial proportion of lipofected mRNAs undergo bona fide splicing in human cells.

## Discussion

In contrast to the assumption that underlies current practice, we show here that a diverse set of mRNA sequences can be spliced following transfection of IVT mRNAs in both HEK293T and HeLa cells. This post-transcriptional splicing of IVT mRNAs occurs at canonical donor and acceptor sites, affects both a bona fide intron and 3’UTR-derived sequences, and depends on the core splicing factor SF3B1. It is worth distinguishing this phenomenon from the delayed, post-transcriptional splicing of endogenous transcripts, which are synthesized in the nucleus and remain associated with nuclear RNA-processing pathways (Boutz et al., 2015). The RNAs studied here are synthesized *in vitro*, capped and polyadenylated before delivery, and so never arise from a nuclear transcription event, yet they become substrates for the spliceosome. These findings have direct implications for the design and interpretation of reporter experiments, and may be relevant to the design of mRNA-based therapies.

Our results indicate that delivering of transcripts as mRNAs rather than as DNA does not, by itself, control for splicing. Indeed, when cells transfected with the CANX dORF bicistronic reporter were treated with the splicing inhibitor pladB, we observed a decrease in ZsGreen, consistent with this reporter producing a false positive signal due to in-frame splicing. We note that SF3B1 inhibition broadly perturbs RNA processing, so the magnitude of this change should not be read as a direct measurement of the fraction of RNA that is spliced. For experiments that rely on transfected mRNAs, RT-PCR or RNA-seq across the delivered transcript, performed with and without a splicing inhibitor, is a straightforward way to detect splicing when it occurs.

Our findings that up to 34% of transfected mRNAs can be spliced along with other published observations (Munoz et al., 2009; Nott et al., 2004; Robson-Dixon & Garcia-Blanco, 2004) indicate that there are robust mechanisms in cells for post-transcriptional splicing of exogenous and endogenous transcripts. Our results suggest that this splicing requires canonical sequence-specific splicing motifs as the CTDSP2 and BCAP29 reporters lacking these motifs are not appreciably spliced. Furthermore, mutation of the major splice donor sequence in the spliced reporters led to use of alternative donors and altered splicing events. While strong evidence for co-transcriptional splicing exists (Carrocci & Neugebauer, 2024), recent studies have identified mature poly(A)-tailed mRNAs with unspliced introns (Drexler et al., 2020), suggesting introns can be spliced at a later timepoint, as has also been seen in intron retention studies (Gill et al., 2017) and microinjection of human cells (Palazzo et al., 2007). This indicates that further analysis is needed to fully understand the sequence rules for post-transcriptional splicing of transfected mRNAs.

How an exogenous, mature mRNA gains access to the nuclear spliceosome remains the central open question raised by this work. Our HCR data show that a substantial fraction of the lipofected reporter is nuclear, but they do not establish where splicing occurs or by what route the RNA reaches the splicing machinery. One straightforward possibility is that lipofected mRNA is captured during mitosis, when the nuclear envelope breaks down, and is spliced once the envelope reforms; under this model splicing would be expected to accumulate with time after delivery and require passage through the cell cycle. An alternative, and not mutually exclusive, possibility is import of the delivered RNA into intact nuclei. Resolving the kinetics of splicing after delivery, and testing whether it depends on cell division, would discriminate between these models, and we are currently pursuing both. If nuclear access does require mitosis, post-transcriptional splicing of delivered mRNA would be expected to be a greater concern in actively dividing cells than in post-mitotic tissues, a distinction that is directly relevant to the design and safety assessment of mRNA therapeutics.

In summary, mRNAs delivered to human cells by lipofectamine are spliced. Whether therapeutic mRNAs delivered by lipid nanoparticles are similarly processed remains to be determined, and we emphasize that our experiments used a transfection reagent, engineered bicistronic reporters and transformed cell lines rather than a clinical formulation; the chemical modifications used in therapeutic mRNAs may further alter nuclear trafficking or spliceosome recognition. Nonetheless, our findings suggest that screening candidate sequences for strong splice sites, and removing them by synonymous substitution where they occur, is a low-cost precaution in mRNA design. More broadly, exogenously delivered mRNA is not necessarily inert to the cell’s RNA-processing machinery, and experiments that rely on this assumption should include controls for splicing.

## Methods

### Generation of bicistronic Lentiviral and *In Vitro* Transcription (IVT) plasmids

A parental mCherry and ZsGreen bicistronic reporter from (Wu et al., 2020) containing MluI restriction enzyme site flanked by STARR-Seq homology arms (Arnold et al., 2013) between the two coding regions was cloned into the lentiviral pCW57.1 (Addgene #41393) backbone. To clone in different 3’UTR regions, the parental plasmid was digested with MluI-HF enzyme (NEB), run on 1.5% agarose gel and gel purified. Gibson cloning reactions using NEBuilder Hifi DNA Assembly Master Mix were performed with digested backbone and PCR amplified insert with 15bp StarrSeq homology arms and transformed into DH5alpha high efficiency competent cells followed by selection on ampicillin(100mg/L)-containing LB plates.

The parental mCherry and ZsGreen bicistronic reporter was also cloned into the pT3TS (Addgene #31830) backbone to allow for T3 *in vitro* transcription of the bicistronic reporter ending with a hardcoded poly(A) tail (29As followed by 14Cs). As before, to clone in different 3’UTR or intron regions Gibson cloning reactions using NEBuilder Hifi master mix were performed with MluI digested backbone and PCR amplified insert with 15bp StarrSeq homology arms and transformed into competent cells, followed by selection on ampicillin-containing LB plates. In all RT-PCR experiments in this paper, we included 21nt Illumina sequencing primer sequences flanking the dORF region, however for the RNA-Seq experiments we generated exactly the same reporters lacking these Illumina primer sites.

### Lentiviral Transduction

To produce lentivirus for transduction, HEK293T cells were transfected using the TransIT-LT1 transfection reagent (Mirus) with DMEM media (Corning) supplemented with 10% FBS (Avantor) and 2mM L-Glutamine (Gibco). The virus was harvested at 48 and 72hpt and transduced in fresh HEK293T cells with polybrene (7ug/mL). Media was replaced the following day. At 48 hours post transduction, cells expressing the reporter were selected with media supplemented with 1ug/mL puromycin. The initial infectivity was determined using a ZE5 cytometer, quantifying the percentage of mCherry-positive cells, and only transductions with less than 30% infectivity to ensure 1 integration event per cell were retained.

### *In Vitro* Transcription (IVT)

The bicistronic reporters in the pT3TS backbone were digested with Sbf1 restriction enzyme (NEB) for 2 hours at 37°C, run on a 1.5% agarose gel and then the band was gel purified using QIAQuick Gel Extraction kit. 6uL of this reaction was used as template for the mMessage mMachine T3 Transcription Kit and the reaction was carried out at 37C for 2 hours. Following transcription, the IVT RNA was incubated with DNAse for 15 minutes at 37C and the RNA was purified using the RNEasy Mini kit. RNA was quantified using the Qubit RNA Broad Range kit.

### mRNA Transfection

For all mRNA transfection experiments, IVT mRNAs were transfected into HEK293T and HeLa cells using the Lipofectamine Messenger Max kit following developer guidelines. For transfection of one well of a pre-seeded 70% confluent 24-well plate, 250ng of IVT mRNA was mixed with 25uL Opti-MEM (OMEM) and 0.75uL Lipofectamine Messenger Max was mixed with 25uL OMEM and both were incubated for 5 mins at RT. The two mixtures were combined and incubated for 10 mins at RT and pipetted dropwise into the well. When pladB was used, it was added to the media at the indicated concentration just prior to transfection.

### RT-PCR Methods

To isolate RNA from cells in 24 well plates, media was removed and 500uL of Trizol Reagent (Invitrogen) was added, and mixed until all cells were detached, the mixture was homogenous and incubated at RT for at least 5 mins. 125uL chloroform was added, sample was shaken, incubated for 2-3 minutes and centrifuged 12,000G for 15mins at 4°C. The supernatant was collected and used as input for the Zymo Direct-zol RNA MicroPrep kit following manufacturer’s instructions and RNA concentration was measured using the Qubit RNA Broad Range kit. cDNA was generated using Superscript First Strand synthesis kit, performing ½ volume reactions with 200ng-1ug of RNA as template. PCR was performed with Phusion polymerase using 1/10 diluted cDNA: 30 cycles of 15s 98°C, 15s 55°C, 60s 72°C with primers: Fw: GGAGAAGAAGATAATATGGCG, Rv: CACGTCGCCCTTCAAGAT.

### Cytometry Methods

HEK293T cells in 24 well plates were washed with 1X PBS and Trypsinized for 6 mins at 37C before resuspension in 500uL media. Cells were analyzed using the Bio-Rad ZE5 Cell Analyzer with 488nm and 561nm lasers and 525/35 and 615/24 emission filters to detect ZsGreen and mCherry fluorescence, respectively. Analysis of cytometry data included gating live cells, singlets and then quantifying the intensity of the cells expressing mCherry and ZsGreen above the background of non-transfected HEK293T cells.

### Hybridization Chain Reaction (HCR) RNA in situ

A set of Molecular Instruments HCR probes (v3.0) with 12 binding sites complementary to the unspliced ZsGreen region of the bicistronic reporters was used to determine transfected mRNA localization in cells. Cells were seeded on PolyL-lysine coated round coverslips in 24 well plates, transfected as detailed above and then coverslips were retrieved, washed with 1X PBS and the cells were fixed with 4% PFA for 15 mins at RT. Fluorescent staining was carried out according to HCR v3.0 protocol using hairpins with AlexaFluor546, and mounted in Mowiol containing Dapi.

### HCR Imaging and Quantification

HCR slides were imaged on a Nikon CSU-W1 inverted spinning disk confocal microscope. Z stacks with 0.5um steps were acquired with a 40X 1.15NA water immersion objective using 561 and 405 lasers and 590/50 and 445/49 emission filters for HCR and Dapi signal respectively. Nuclei were segmented using Cellpose (Pachitariu, 2025) on the Dapi signal and number of HCR puncta were found by local maxima in Python 3.11. Nuclear puncta were counted inside the masks created for the Dapi channel.

### RNA Sequencing Methods

mRNA was captured manually from 100 ng of high-quality total RNA, as assessed using the Bioanalyzer (Agilent Technologies), with the Watchmaker mRNA Library Prep Kit (Watchmaker Genomics, Cat. No. 7BK0001-096) at a 1/5th reaction volume. Poly(A)-isolated mRNA was resuspended in 5.4 µL fragmentation mix. mRNA was fragmented for 10 min at 85°C according to the manufacturer’s directions and then placed on a 384-well magnetic block (SPT Labtech, Cat. No. 3268-02008) to separate the fragmented mRNA. First-strand cDNA synthesis was performed by manually transferring 5 µL of the fragmented mRNA into a 384-well PCR microplate (Eppendorf, Cat. No. 951020702), containing 2 µL of the first-strand cDNA synthesis reaction master mix. Second-strand synthesis was carried out per protocol at the miniaturization scale. Adapters were ligated by adding 1 µL of IDT xGen Stubby Adapter diluted to 1 µM in Buffer EB (QIAgen, Cat. No. 19086). The adapter-ligated material was purified using the SPRIselect bead-based reagent (Beckman Coulter, Cat. No. B23318) at 0.7X and eluted in 4 µL of Buffer EB. The purified adapter-ligated libraries were PCR-amplified for 13 cycles using 3 µL of purified library, 2 µL IDT xGen Unique Dual Indexing Primers (IDT, Cat. No. 10005921), and 5 µL Equinox Amplification Master Mix (2X), with annealing at 55°C for 30 seconds and extension at 72°C for 30 seconds. The indexed libraries were purified using SPRIselect at 1X and eluted in 10 µL of Buffer EB. The resulting short fragment libraries were assessed for quality and quantity using the Bioanalyzer and Qubit Flex Fluorometer (Life Technologies). Equal molar libraries were pooled, quantified, and sequenced on the AVITI24 (Element Biosciences) on a 2×75 Cloudbreak Freestyle High Output flow cell (Cat. No. 860-00015), using AVITI OS 3.4.2 with the following read length: 8 bp Index1, 8 bp Index2, 76 bp Read1, and 76 bp Read2. Following sequencing, Bases2Fastq v2.2.0 was run to demultiplex reads for all libraries and generate FASTQ files.

### RNA-seq Alignment

Paired-end RNA-seq reads (75 bp) were aligned to a custom reference genome consisting of the human genome assembly (hg38) supplemented with a gene-specific reporter construct sequence (bicistronic minigene) for each target gene (BCAP, CANX, HOXB7, CTDSP2, PHIP, HSP90AA1). Separate STAR indices were built for each gene using STAR v2.7.11b with --sjdbOverhang 74. Reads were aligned in two-pass mode (--twopassMode Basic) with the following parameters: end-to-end alignment (--alignEndsType EndToEnd), only uniquely mapping reads retained (--outFilterMultimapNmax 1), zero mismatches permitted (--outFilterMismatchNmax 0), minimum splice junction overhang of 6 nt for both novel and annotated junctions (--alignSJoverhangMin 6, --alignSJDBoverhangMin 6), and non-canonical intron motifs removed (--outFilterIntronMotifs RemoveNoncanonical). The strand of each alignment was inferred from the intron motif (--outSAMstrandField intronMotif). Output BAM files were coordinate-sorted and indexed with SAMtools.

### Splice Junction Quantification

Splice junction quantification was performed using a custom Python script (pysam v0.23.3). Only primary, uniquely mapped, non-supplementary alignments were considered. A read was classified as supporting a specific splice junction if its CIGAR string contained an N operation flanked by at least 6 matched bases (M/=/X) on each side. The donor coordinate was defined as the last exonic base before the intron (1-based), and the acceptor coordinate as the first exonic base after the intron. The number of reads supporting an exact donor–acceptor pair is reported as exact junction reads. For each splice site, unspliced reads were counted within a 12-nt window centered on the splice site boundary (half-window = 6 nt): for a donor site at position d, the window spans [d − 5, d + 6]; for an acceptor site at position a, the window spans [a − 6, a + 5]. A read was counted as unspliced if: (i) its CIGAR string contained no N operations (indicating no spliced alignment across an intron) and no D operations (indicating no deletion relative to the reference genome); and (ii) it continuously covered the entire 12-nt window without interruption. Duplicate alignments sharing the same read name, FLAG, reference start, and CIGAR string were counted only once.

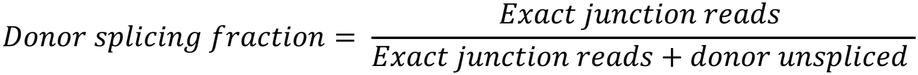

These fractions represent the proportion of reads at each splice site that support splicing at the specific junction, as opposed to spanning the site as continuous, unspliced pre-mRNA. Only junctions within the first 2,100 bp of the reporter construct were retained for analysis. Welch’s t-test on logit-transformed ratios of splicing was used to calculate p-values in Figure 2E. A value of 10^-7^ was added to each ratio before log-transformation to account for values of 0.

### SpliceAI implementation

Splice site prediction was performed using SpliceAI (v1.3.1) in custom sequence scoring mode. For each input sequence, a 10,000-nucleotide context window was applied by padding sequences with N’s on both ends (5,000 nt per side) prior to model input, following the approach recommended by the authors (https://github.com/Illumina/SpliceAI). Predictions were obtained by averaging the outputs of the five pre-trained SpliceAI ensemble models. For each nucleotide position, the raw per-position acceptor and donor splice site probability scores were extracted directly from the model output arrays, yielding a full positional probability profile across the length of each sequence rather than the single maximum delta score reported in the standard VCF output. Results were compiled into a per-position table including sequence identity, nucleotide position, nucleotide identity, and acceptor and donor probabilities, and exported for downstream visualization.

## Acknowledgments

We thank Randal Halfmann for gifting us an aliquot of pCW57.1. We thank Anthony Treichel for developing the low cost RNA-seq method using the Watchmaker kit. We thank members of the Bazzini lab for critical feedback on this project. We thank Robb Krumlauf for manuscript feedback. This study was supported by the Stowers Institute for Medical Research. We thank various technology centers at the Stowers Institute including Sequencing and Discovery Genomics, Media prep, Cells, Tissues and Organoids center and the Electron and Light Microscopy center. A.A.B. was awarded a US National Institutes of Health grant (NIH R01 GM136849, NIH R21OD034161 and NIH R35GM161459). This work was performed as part of thesis research for D.B.A. at the Graduate School of the Stowers Institute for Medical Research. This work was performed as part of post-doctoral training for C.W.B. at the Stowers Institute for Medical Research. Original data underlying this manuscript can be accessed from the Stowers Original Data Repository at https://www.stowers.org/research/publications/LIBPB-2636.

---

**Extended Figure 1.**
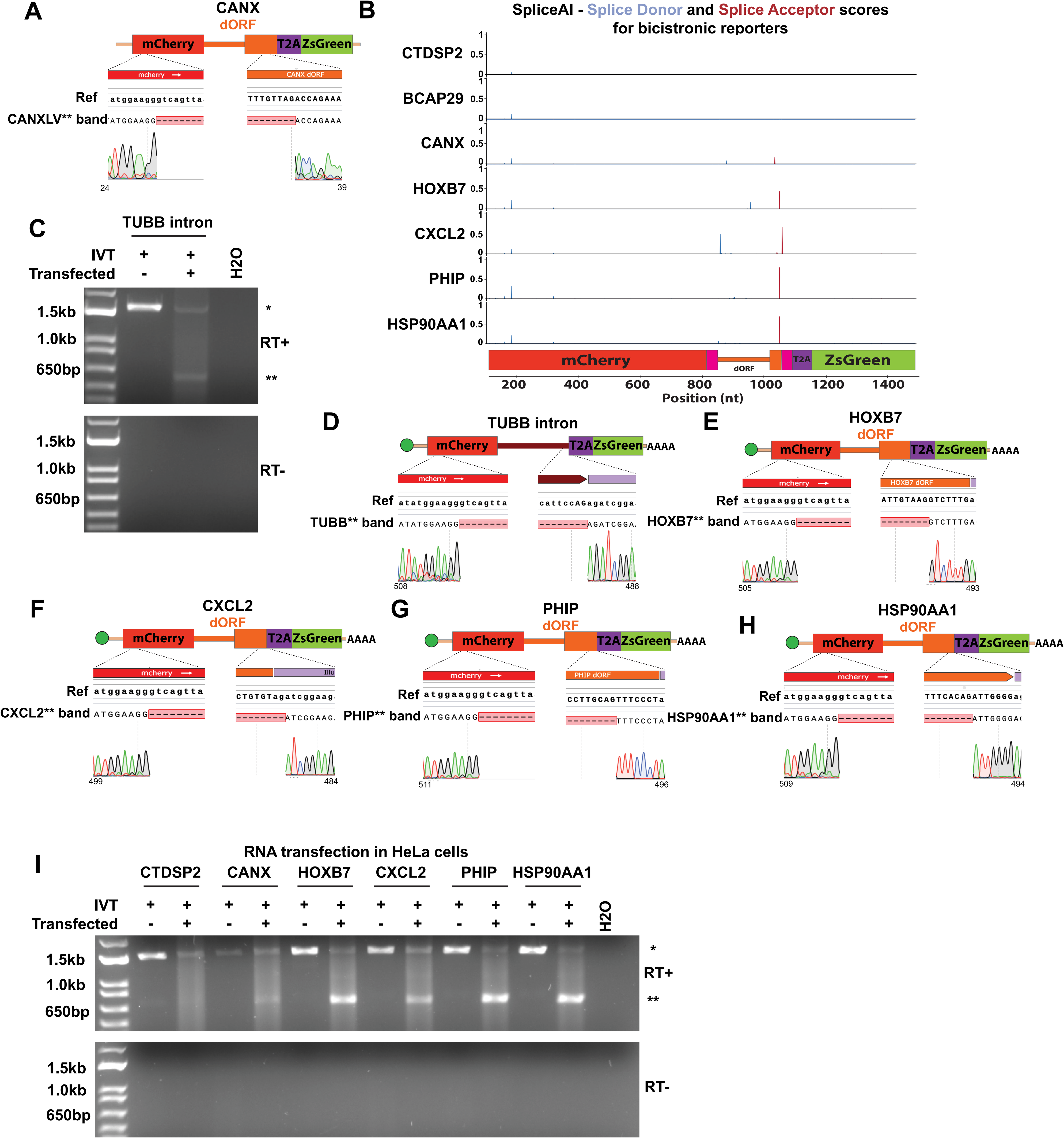
(**A**) Sanger sequencing data from ** band isolated from Figure 1B from lentivirally transduced bicistronic reporter containing CANX 3’UTR sequence (CANXLV** band). (**B**) Per nucleotide SpliceAI scores for the bicistronic reporters containing 3’UTR sequence from CTDSP2, BCAP29, CANX, HOXB7, PHIP and HSP90AA1 indicating spice acceptors present in all except CTDSP2 and BCAP29 constructs. (**C**) Agarose gel of RT-PCR product of a bicistronic reporter containing the TUBB intron transfected as mRNA into HEK293T cells. Sanger sequencing data from ** band isolated from Figure 1H or Extended Figure 1C from transfected bicistronic reporters mRNA containing (**D**) TUBB intron or 3’UTR sequence from (**E**) HOXB7, (**F**) CXCL2, (**G**) PHIP or (**H**) HSP90AA1 transfected as mRNA into HEK293T cells. (**I**) Agarose gel of RT-PCR products from bicistronic CTDSP2, CANX, HOXB7, CXCL2, PHIP and HSP90AA1 reporters transfected as mRNA in HeLa cells. H2O: no template PCR control; RT+: reverse transcription reactions contained reverse transcriptase; RT-: no reverse transcriptase. * indicates expected RT-PCR product, ** indicates smaller PCR product.

**Extended Figure 2.**
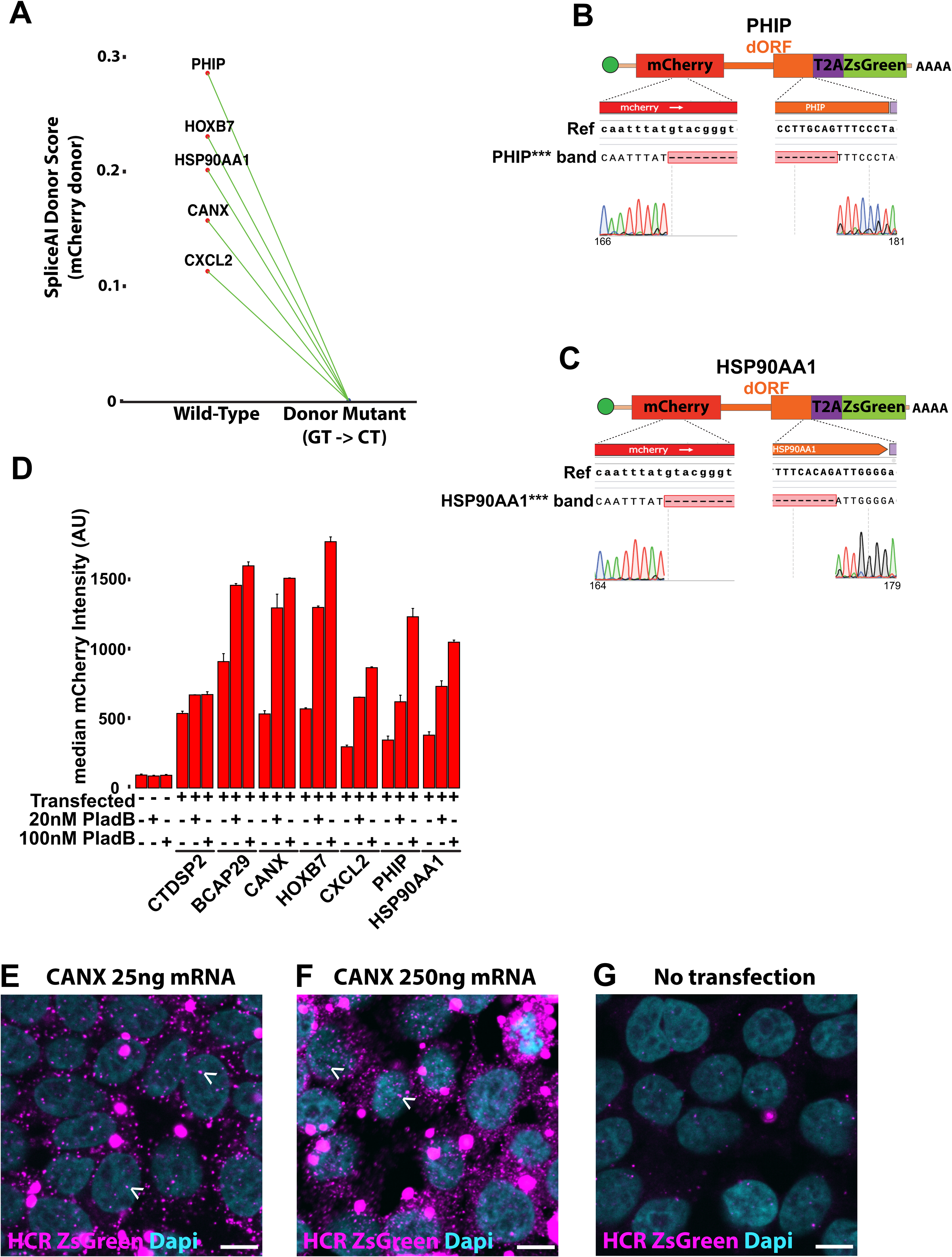
(**A**) Splice AI scores of the wild-type (“WT”) canonical splice donor or canonical splice donor containing a 1nt mutation (“Donor Mutant”) in the context of the bicistronic reporter shown in Figure 2A. Sanger sequencing data from *** band isolated from Figure 2B from bicistronic PHIP (**B**) or HSP90AA1 (**C**) transfected as mRNA into HEK293T cells. (**D**) Quantification of mCherry fluorescence from HEK293T cells treated with DMSO, 20nM pladB or 100nM pladB 4 hours post mRNA transfection of bicistronic CANX, HOXB7, CXCL2, PHIP and HSP90AA1 reporters. (**E-G**) HEK293T cells with CANX bicistronic reporter transfected as mRNA at 25ng (**E**), 250ng (**F**) and no transfection (**G**) stained with HCR ZsGreen probe (magenta) and Dapi (cyan). Arrowheads indicate nuclear signal in transfected cells. Scale bar: 10um.

## Notes

### Competing Interest Statement

The authors have declared no competing interest.

## References

Akirtava, C., May, G. E., & McManus, C. J. (2022). False-positive IRESes from Hoxa9 and other genes resulting from errors in mammalian 5’ UTR annotations. Proc Natl Acad Sci U S A, 119(36), e2122170119. 10.1073/pnas.2122170119

Arnold, C. D., Gerlach, D., Stelzer, C., Boryn, L. M., Rath, M., & Stark, A. (2013). Genome-wide quantitative enhancer activity maps identified by STARR-seq. Science, 339(6123), 1074–1077. 10.1126/science.1232542

Baranick, B. T., Lemp, N. A., Nagashima, J., Hiraoka, K., Kasahara, N., & Logg, C. R. (2008). Splicing mediates the activity of four putative cellular internal ribosome entry sites. Proc Natl Acad Sci U S A, 105(12), 4733–4738. 10.1073/pnas.0710650105

Bazzini, A. A., Johnstone, T. G., Christiano, R., Mackowiak, S. D., Obermayer, B., Fleming, E. S., Vejnar, C. E., Lee, M. T., Rajewsky, N., Walther, T. C., & Giraldez, A. J. (2014). Identification of small ORFs in vertebrates using ribosome footprinting and evolutionary conservation. EMBO J, 33(9), 981–993. 10.1002/embj.201488411

Bert, A. G., Grepin, R., Vadas, M. A., & Goodall, G. J. (2006). Assessing IRES activity in the HIF-1alpha and other cellular 5’ UTRs. RNA, 12(6), 1074–1083. 10.1261/rna.2320506

Boutz, P. L., Bhutkar, A., & Sharp, P. A. (2015). Detained introns are a novel, widespread class of post-transcriptionally spliced introns. Genes Dev, 29(1), 63–80. 10.1101/gad.247361.114

Carrocci, T. J., & Neugebauer, K. M. (2024). Emerging and re-emerging themes in co-transcriptional pre-mRNA splicing. Mol Cell, 84(19), 3656–3666. 10.1016/j.molcel.2024.08.036

Deutsch, E. W., Kok, L. W., Mudge, J. M., Valls, C. F., Jungreis, I., Ruiz-Orera, J., Sun, Z., Kusebauch, U., Fierro-Monti, I., Abelin, J. G., Alba, M. M., Aspden, J. L., Bandyopadhyay, S., Banerjee, K., Baranov, P. V., Bazzini, A. A., Bourassa, F., Bruford, E. A., Calviello, L.,…van Heesch, S. (2026). Expanding the human proteome with microproteins and peptideins. Nature. 10.1038/s41586-026-10459-x

Drexler, H. L., Choquet, K., & Churchman, L. S. (2020). Splicing Kinetics and Coordination Revealed by Direct Nascent RNA Sequencing through Nanopores. Mol Cell, 77(5), 985–998 e988. 10.1016/j.molcel.2019.11.017

Gill, J., Park, Y., McGinnis, J. P., Perez-Sanchez, C., Blanchette, M., & Si, K. (2017). Regulated Intron Removal Integrates Motivational State and Experience. Cell, 169(5), 836–848 e815. 10.1016/j.cell.2017.05.006

Hellen, C. U., & Sarnow, P. (2001). Internal ribosome entry sites in eukaryotic mRNA molecules. Genes Dev, 15(13), 1593–1612. 10.1101/gad.891101

Jaganathan, K., Kyriazopoulou Panagiotopoulou, S., McRae, J. F., Darbandi, S. F., Knowles, D., Li, Y. I., Kosmicki, J. A., Arbelaez, J., Cui, W., Schwartz, G. B., Chow, E. D., Kanterakis, E., Gao, H., Kia, A., Batzoglou, S., Sanders, S. J., & Farh, K. K. (2019). Predicting Splicing from Primary Sequence with Deep Learning. Cell, 176(3), 535–548 e524. 10.1016/j.cell.2018.12.015

Jang, S. K., Krausslich, H. G., Nicklin, M. J., Duke, G. M., Palmenberg, A. C., & Wimmer, E. (1988). A segment of the 5’ nontranslated region of encephalomyocarditis virus RNA directs internal entry of ribosomes during in vitro translation. J Virol, 62(8), 2636–2643. 10.1128/JVI.62.8.2636-2643.1988

Kim Guisbert, K. S., Mossiah, I., & Guisbert, E. (2020). Titration of SF3B1 Activity Reveals Distinct Effects on the Transcriptome and Cell Physiology. Int J Mol Sci, 21(24). 10.3390/ijms21249641

Koch, P., Zhang, Z., Genuth, N. R., Susanto, T. T., Haimann, M., Khmelinskaia, A., Byeon, G. W., Dey, S., Barna, M., & Leppek, K. (2025). A versatile toolbox for determining IRES activity in cells and embryonic tissues. EMBO J, 44(9), 2695–2724. 10.1038/s44318-025-00404-5

Kotake, Y., Sagane, K., Owa, T., Mimori-Kiyosue, Y., Shimizu, H., Uesugi, M., Ishihama, Y., Iwata, M., & Mizui, Y. (2007). Splicing factor SF3b as a target of the antitumor natural product pladienolide. Nat Chem Biol, 3(9), 570–575. 10.1038/nchembio.2007.16

Kozak, M. (2005). A second look at cellular mRNA sequences said to function as internal ribosome entry sites. Nucleic Acids Res, 33(20), 6593–6602. 10.1093/nar/gki958

Loughran, G., Andreev, D. E., Terenin, I. M., Namy, O., Mikl, M., Yordanova, M. M., McManus, C. J., Firth, A. E., Atkins, J. F., Fraser, C. S., Ignatova, Z., Iwasaki, S., Kufel, J., Larsson, O., Leidel, S. A., Mankin, A. S., Mariotti, M., Tanenbaum, M. E., Topisirovic, I.,…Baranov, P. V. (2025). Guidelines for minimal reporting requirements, design and interpretation of experiments involving the use of eukaryotic dual gene expression reporters (MINDR). Nat Struct Mol Biol, 32(3), 418–430. 10.1038/s41594-025-01492-x

Mailliot, J., & Martin, F. (2018). Viral internal ribosomal entry sites: four classes for one goal. Wiley Interdiscip Rev RNA, 9(2). 10.1002/wrna.1458

Mudge, J. M., Ruiz-Orera, J., Prensner, J. R., Brunet, M. A., Calvet, F., Jungreis, I., Gonzalez, J. M., Magrane, M., Martinez, T. F., Schulz, J. F., Yang, Y. T., Alba, M. M., Aspden, J. L., Baranov, P. V., Bazzini, A. A., Bruford, E., Martin, M. J., Calviello, L., Carvunis, A. R.,…van Heesch, S. (2022). Standardized annotation of translated open reading frames. Nat Biotechnol, 40(7), 994–999. 10.1038/s41587-022-01369-0

Munoz, M. J., Perez Santangelo, M. S., Paronetto, M. P., de la Mata, M., Pelisch, F., Boireau, S., Glover-Cutter, K., Ben-Dov, C., Blaustein, M., Lozano, J. J., Bird, G., Bentley, D., Bertrand, E., & Kornblihtt, A. R. (2009). DNA damage regulates alternative splicing through inhibition of RNA polymerase II elongation. Cell, 137(4), 708–720. 10.1016/j.cell.2009.03.010

Nobuta, R., Machida, K., Sato, M., Hashimoto, S., Toriumi, Y., Nakajima, S., Suto, D., Imataka, H., & Inada, T. (2020). eIF4G-driven translation initiation of downstream ORFs in mammalian cells. Nucleic Acids Res, 48(18), 10441–10455. 10.1093/nar/gkaa728

Nott, A., Le Hir, H., & Moore, M. J. (2004). Splicing enhances translation in mammalian cells: an additional function of the exon junction complex. Genes Dev, 18(2), 210–222. 10.1101/gad.1163204

Pachitariu, M. R., M.; Stringer, C. (2025). Cellpose-SAM: superhuman generalization for cellular segmentation. bioRxiv. 10.1101/2025.04.28.651001

Palazzo, A. F., Springer, M., Shibata, Y., Lee, C. S., Dias, A. P., & Rapoport, T. A. (2007). The signal sequence coding region promotes nuclear export of mRNA. PLoS Biol, 5(12), e322. 10.1371/journal.pbio.0050322

Robson-Dixon, N. D., & Garcia-Blanco, M. A. (2004). MAZ elements alter transcription elongation and silencing of the fibroblast growth factor receptor 2 exon IIIb. J Biol Chem, 279(28), 29075–29084. 10.1074/jbc.M312747200

Sahin, U., Kariko, K., & Tureci, O. (2014). mRNA-based therapeutics--developing a new class of drugs. Nat Rev Drug Discov, 13(10), 759–780. 10.1038/nrd4278

Sherlock, M. E., Segar, K. E., & Kieft, J. S. (2026). A bicistronic viral genome uses a compact type IV IRES near its 3’ end to express a transmembrane protein. Cell Rep, 45(2), 116982. 10.1016/j.celrep.2026.116982

Van Eden, M. E., Byrd, M. P., Sherrill, K. W., & Lloyd, R. E. (2004). Demonstrating internal ribosome entry sites in eukaryotic mRNAs using stringent RNA test procedures. RNA, 10(4), 720–730. 10.1261/rna.5225204

Wu, Q., Wright, M., Gogol, M. M., Bradford, W. D., Zhang, N., & Bazzini, A. A. (2020). Translation of small downstream ORFs enhances translation of canonical main open reading frames. EMBO J, 39(17), e104763. 10.15252/embj.2020104763

